# Precision pan-omic profiling of the bone marrow stromal niche defines drug-resistance signatures in FLT3-mutated AML

**DOI:** 10.64898/2026.12.17.774914

**Authors:** Raghuveera Kumar Goel, Sunil K. Joshi, Sammantha Avaylon, Stephen Christy, Indranil Paul, Grace Potter, Matthew Newman, Szu-Wei Lin, McKenna Finley, Daniel Bottomly, Sadhna Phanse, Carl White, Marina A. Gritsenko, Hiba Midouane, Julie A. Reisz, Angelo D’Alessandro, Chelsea Hutchinson-Bunch, Karl K. Weitz, Rosalie K. Chu, Sara JC Gosline, Paul D. Piehowski, Cristina E. Tognon, Shannon K. McWeeney, Andrew Emili, Elie Traer

## Abstract

Activating mutations in FMS-like tyrosine kinase 3 (FLT3), most commonly FLT3 internal tandem duplication (FLT3-ITD), occur in approximately 25% of patients with acute myeloid leukemia (AML). FLT3-ITD is associated with high leukemic burden, relapse and inferior outcomes despite FLT3 inhibitor therapy. While therapeutic resistance is often attributed to clonal evolution of leukemic blasts, the bone marrow stromal niche remains largely uncharacterized during FLT3-targeted therapy, obscuring its role in treatment response, leukemic persistence and relapse. To address this gap, we generated longitudinal transcriptomic, proteomic, phosphoproteomic and metabolomic profiles of bone marrow stromal cells from five older FLT3-mutated AML patients treated with frontline gilteritinib and subsequent decitabine. Integrative analyses of serial stromal profiles identified robust microenvironmental drug-response programs associated with FLT3 inhibitor resistance and clinical remission. IL18 emerged as a prominently upregulated inflammatory cytokine in the bone marrow stroma of FLT3 inhibitor-resistant patients, implicating stromal inflammatory remodeling in leukemic persistence during FLT3-targeted therapy. Investigation of the stromal IL18-blast receptor signaling axis in an independent BeatAML cohort (n=444) provided further evidence for a non-cell-autonomous mechanism of therapeutic resistance, with receptor-associated signaling dependencies and expression linked to inferior survival and treatment refractoriness. Recombinant IL18 attenuated gilteritinib efficacy in primary FLT3-ITD⁺ AML cells, providing further functional evidence for its role in therapeutic resistance. Together, these findings reveal dynamic remodeling of the bone marrow stromal niche during treatment response and resistance, implicating stromal IL18 signaling as a mediator of FLT3 inhibitor resistance and a candidate therapeutic vulnerability in FLT3-mutated AML.

## INTRODUCTION

Acute myeloid leukemia (AML) is a genetically and clinically heterogeneous malignancy characterized by clonal expansion of immature myeloid precursors and impaired normal hematopoiesis. Mutations in FMS-like tyrosine kinase 3 (FLT3) occur in approximately one-third of newly diagnosed AML cases, with FLT3 internal tandem duplication (FLT3-ITD) accounting for approximately 25% of cases and historically associated with high leukemic burden, increased relapse risk, and inferior survival^1^. The introduction of FLT3 inhibitors has substantially improved outcomes in FLT3-mutated AML. Midostaurin combined with intensive chemotherapy is approved for newly diagnosed FLT3-mutated AML^2^; quizartinib combined with chemotherapy followed by continuation monotherapy is approved for newly diagnosed FLT3-ITD-positive AML^3^; and gilteritinib is approved for relapsed or refractory FLT3-mutated disease^4, 5^. Nevertheless, resistance and relapse remain major clinical challenges, reflecting both leukemic cell-intrinsic mechanisms and extrinsic influences from the bone marrow microenvironment^4, 6, 7^.

Increasing evidence supports a critical role for the bone marrow microenvironment, particularly stromal cells, in shaping therapeutic responses in AML. Bone marrow stromal cells can protect AML cells through adhesive interactions, cytokine and growth-factor signaling, metabolic support and inflammatory remodeling^7, 8^. In FLT3-mutated AML, stromal-mediated resistance to FLT3 inhibitors has been linked to persistent ERK signaling, and recent work suggests that the AML microenvironment may contribute to early gilteritinib resistance before the emergence of fully cell-intrinsic resistant clones^4, 9^.

While prior efforts have largely focused on profiling leukemic blasts, the molecular determinants of drug response and resistance embedded within the stromal compartment of the AML bone marrow niche remain poorly understood^6^. Given the dynamic crosstalk between stromal cells and leukemic cells, comprehensive longitudinal profiling of stromal cell states before and after FLT3 inhibitor (FLT3i) therapy may provide insight into microenvironmental mechanisms of persistence and reveal therapeutically accessible vulnerabilities^7, 8^.

In this study, we performed integrative pan-omic analyses spanning transcriptomics, proteomics, phosphoproteomics and metabolomics of *ex vivo* cultured bone marrow stromal cells from patients with FLT3-mutated AML treated with frontline gilteritinib, and subsequent decitabine-based therapy guided by clinical course. Through robust data integration analysis, we identified patient-specific stromal drug-response signatures encompassing secreted and membrane-bound mediators of leukemia-niche crosstalk. These analyses implicated IL18-driven stromal inflammatory remodeling as a candidate mechanism of leukemic persistence during FLT3-targeted therapy.

## RESULTS

### Clinical response stratification defines stromal multi-omic comparisons after frontline gilteritinib-based therapy

We studied a longitudinal series of five patients with FLT3-mutated AML treated with frontline gilteritinib/+decitabine-based therapy and profiled bone marrow stromal cells before and after treatment (**Fig. 1A**). Because residual bone marrow blast burden after therapy provides a direct clinical measure of leukemic persistence under FLT3 inhibition, we used post-treatment blast percentage to stratify patients into response groups. Patients with substantial residual blasts (40%) were classified as high resistance (hR), those with partial blast reduction but persistent disease (8-14% blasts) as moderate resistance (mR), and those achieving blast clearance consistent with clinical remission (<5% blasts) as the remission group (cRem). This clinically anchored stratification enabled downstream stromal multi-omic signatures to be interpreted in relation to the degree of leukemia persistence following frontline gilteritinib-based therapy (**Fig. 1B**). All patients harbored FLT3 mutations as the defining eligibility criterion. Co-occurring alterations including NPM1, TET2, and WT1 mutations, variable FLT3-ITD allelic ratios and heterogeneous cytogenetic findings were present across the cohort. Patients ranged in age from 63 to 84 years, reflecting the population in which frontline FLT3 inhibitor and hypomethylating-agent therapy is most commonly deployed and for which mechanistic microenvironmental data are most limited.

**Figure 1.**
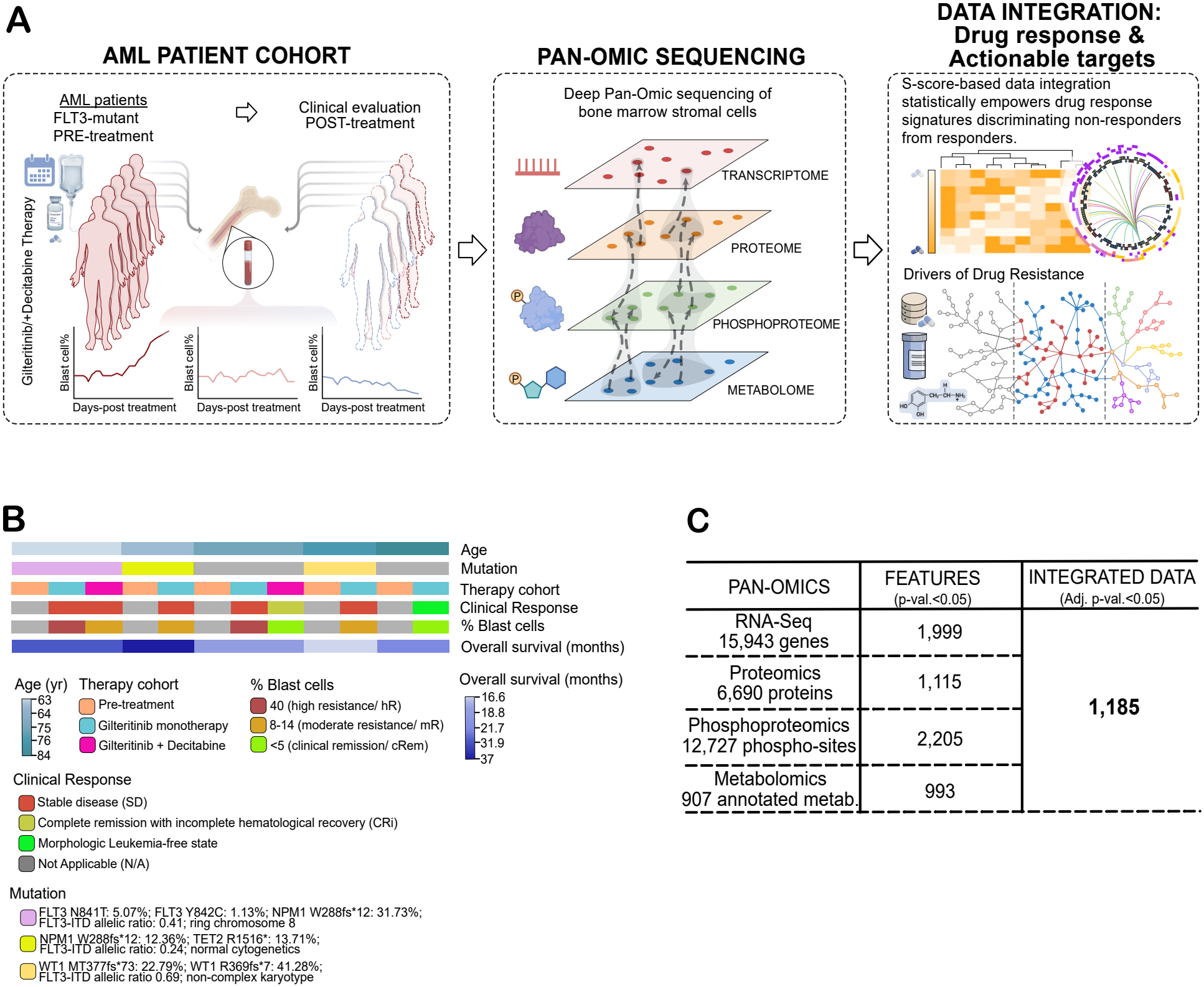
Clinical response stratification and stromal pan-omic profiling of FLT3-mutated AML treated with frontline gilteritinib-based therapy. **A.** Schematic overview of the study design. Bone marrow stromal cells were collected from patients with FLT3-mutated AML before and after frontline gilteritinib- or gilteritinib+decitabine-based therapy, followed by pan-omic profiling across transcriptomic, proteomic, phosphoproteomic and metabolomic layers. Multi-omic datasets were integrated using an S score framework to define stromal drug-response signatures and prioritize candidate mediators of therapeutic resistance. **B.** Clinical and molecular annotation of the longitudinal patient series. The annotation includes treatment exposure, clinical response, residual blast percentage, duration of remission, overall survival, co-occurring mutations, FLT3-ITD allelic ratio and cytogenetic findings. Patients were stratified by post-treatment residual bone marrow blast burden into high resistance (hR), moderate resistance (mR) or clinical remission (cRem) groups. **C.** Summary of differential feature counts from individual omic analyses, including transcripts, proteins, phosphosites, and annotated metabolites identified at nominal significance, together with significant S score-integrated stromal response features, defined using Benjamini-Hochberg-adjusted p<0.05.

To identify stromal molecular programs associated with these clinically defined response states, we generated longitudinal transcriptomic, proteomic, phosphoproteomic and metabolomic profiles from matched bone marrow stromal specimens. These data were integrated using an S score framework, which converts modality-specific differential signals into normalized, dataset-weighted z-scores in a meta-analytic framework, prioritizing genes with concordant cross-omic support while attenuating platform-specific noise. Within individual platforms, differential features reaching nominal significance (unadjusted p<0.05) included 1,999 transcripts, 1,115 proteins, 2,205 phosphosites and 993 HMDB-annotated metabolites (**Supplementary Table 1**). Aggregating weighted z-scores across concordant omics layers on a per-gene basis increased statistical power to resolve consistent cross-platform signal, yielding a statistically refined multi-omic response signature comprising 1,185 features that reached significance by Benjamini-Hochberg-adjusted S score p-value (adjusted p<0.05) across all three drug response groups (**Fig. 1C**). This design enabled stromal drug-response signatures to be interpreted in relation to clinically defined resistance and remission states following frontline therapy to FLT3-mutant AML.

### Integrated pan-omic signatures define stromal pathways associated with FLT3 inhibitor response

Unsupervised PCA of the batch-corrected patient-wise S score matrix separated stromal profiles according to clinically defined response state, indicating that residual leukemic burden after FLT3 inhibition was associated with coordinated multi-omic remodeling of the bone marrow stroma (**Fig. 2A**). Differential analysis of the integrated S score data identified response-specific stromal features across high-resistance, moderate-resistance, and clinical-remission states (**Fig. 2B and 2C; Supplementary Table 2**). The hR state was characterized by upregulation of stromal inflammatory and metabolic remodeling features, including CX3CL1, LPAR1, CD36, ACSM3 and MMP13. The mR state showed a distinct pattern, with upregulation of cell-cycle and replication-associated features including TOP2A, MCM3, MCM4, STMN1 and ATAD2. In contrast, the cRem state was marked by upregulation of stromal matrix-remodeling and tissue-repair-associated features, including COMP, HTRA1, MMP1, SFRP4, CRLF1, PTHLH, IGF2 and IL33.

**Figure 2.**
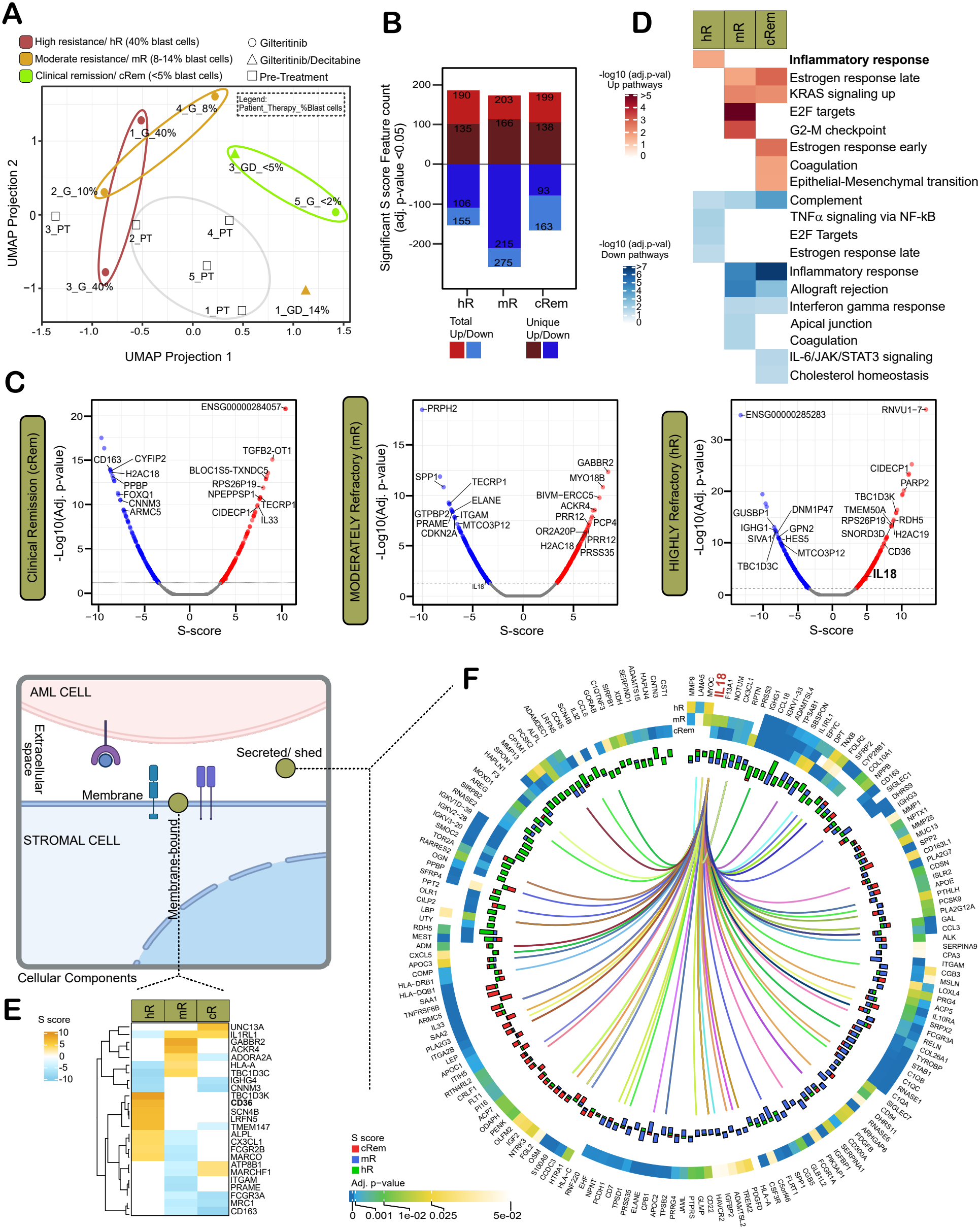
Integrated pan-omic S score analysis defines FLT3i response-specific stromal programs. **A.** UMAP projection of the patient-wise integrated S score matrix, showing separation of clinically defined response groups (high resistance [hR], red; moderate resistance [mR], gold; clinical remission [cRem], green) and treatment (pre-treatment, square; gilteritinib, circle; gilteritinib/decitabine, triangle); percentages indicate post-treatment bone marrow blast burden per patient. **B.** Number of significant (adjusted p<0.05) upregulated and downregulated integrated S score features per response group, shown as both total counts and counts unique to each group. **C.** Volcano plots depicting integrated S score profiles of stromal cells in cRem, mR and hR (post- versus pre-treatment; left to right), with significantly upregulated (red) and downregulated (blue) representative features (adjusted p<0.05) labelled. **D.** Hallmark MSigDB pathway over-representation (-log₁₀ p-value) among significantly up- and downregulated S score features (adjusted p<0.05) for each response group. **E.** Representative annotated membrane proteins among significant S score-integrated features across hR, mR and cRem. **F.** Ligands and secreted proteins identified among significant S score-integrated features (adjusted p<0.05) across hR, mR, and cRem, curated using established human ligand and secretome reference databases. Shared Gene Ontology Biological Processes (GO BP) annotations between ligands and secreted proteins, including IL18, are shown.

Hallmark MSigDB over-representation analysis provided pathway-level context for these integrated stromal signatures (**Fig. 2D; Supplementary Table 3**). The inflammatory response program was most evident in the hR state, supporting a model in which persistent AML after FLT3 inhibition is accompanied by inflammatory remodeling of the stromal niche. This inflammatory state was accompanied by upregulation of lipid-transport and fatty-acid metabolic features, including CD36 and ACSM3, suggesting coupling between inflammatory signaling and metabolic adaptation in the FLT3i-resistant stroma. We further confirmed increased CD36 expression in hR stromal cells from FLT3 inhibitor-treated patients, supporting CD36 as a lipid-transport-associated feature of the resistant bone marrow niche (**Supplementary Fig. 1A)**. Consistently, Reactome analysis of the metabolomic data showed enrichment of E-series and D-series resolvin biosynthetic pathways, suggesting enhanced processing of polyunsaturated fatty acids to produce lipid mediators in the resistant bone marrow niche (**Supplementary Fig. 1B**).

mR stromal cells were instead associated with proliferative and growth-associated programs, including E2F targets and G2-M checkpoint enrichment, consistent with an intermediate stromal state marked by adaptive cell-cycle activation rather than a dominant inflammatory phenotype (**Fig. 2D)**. Clinical remission showed a contrasting pattern, with enrichment of extracellular matrix and stromal remodeling programs, including coagulation and epithelial-mesenchymal transition signatures, alongside depletion of inflammatory response, complement, allograft-rejection, IL-6/JAK/STAT3 signaling and cholesterol-homeostasis programs. The depletion of cholesterol-homeostasis genes, including ACAT2, SCD and TM7SF2, further supports attenuation of metabolic niche-support programs in the remission state. Together, these integrated S score analyses define clinically aligned stromal response states and emphasize inflammatory stromal remodeling as a dominant feature of resistance to frontline gilteritinib-based therapy.

### IL18 defines an actionable stromal-AML signaling axis in FLT3 inhibitor resistance

Because stromal effects on AML persistence are mediated through cell-surface and soluble signaling, we next focused the integrated S score dataset on annotated mediators of leukemia-niche crosstalk. Mapping the integrated features to high-confidence membrane^10, 11^ and secretome resources^12, 13, 14^ identified 182 membrane-associated proteins and 176 ligand proteins (**Fig. 2E and F; Supplementary Table 2**). Within this curated ligand set, IL18 emerged as the most highly upregulated ligand in the hR state (S score +4.33, adjusted p=0.0017). Among membrane hits, the DAP12-coupled activating receptors CLEC5A and SIRPB1 were selectively induced in hR, while CD36 and LPAR1 were also captured within this set, consistent with the lipid-sensing program described above.

Reactome enrichment of the annotated secretome and membrane proteome converged on Interleukin-18 Signaling and Interleukin-1 Processing, together with Regulation of Toll-like Receptor Signaling by Endogenous Ligands, DAP12 Interactions, and Scavenging by Class B Receptors, among pathways upregulated in the hR state (**Fig. 3A; Supplementary Table 3**). By contrast, mR showed significant enrichment of O-glycosylation-related terms driven by the ECM glycoproteins SBSPON, SPON1 and ADAMTSL2 (adjusted p=0.014), while cRem showed convergent upregulation of ECM Organization/Proteoglycans (COMP, LAMA5, TNXB, ITGA2B, MMP1, HTRA1; adjusted p=0.007-0.013) and RA Biosynthesis/Signaling driven by CYP26B1, DHRS9 and RDH5 (adjusted p=0.008-0.019; **Fig. 3A; Supplementary Table 3**), neither of which implicated IL18 or its upstream regulators. Among downregulated pathways, Interleukin-18 Signaling and Pyroptosis were enriched specifically in mR, while Interleukin-10 Signaling, Chemokine Receptor Binding and Neutrophil Degranulation were enriched in mR and cRem but not hR (adjusted p<0.05), a distribution consistent with an IL18-centered inflammatory secretory program that is selectively sustained in the high-resistance niche and only partially resolved in intermediate and remission states. Corroborating this signature, IL18 protein was markedly increased in matched hR stromal cells following gilteritinib treatment relative to the corresponding pre-treatment specimens (**Fig. 3B**), establishing IL18 upregulation as a treatment-associated, patient-intrinsic feature of the resistant niche.

**Figure 3.**
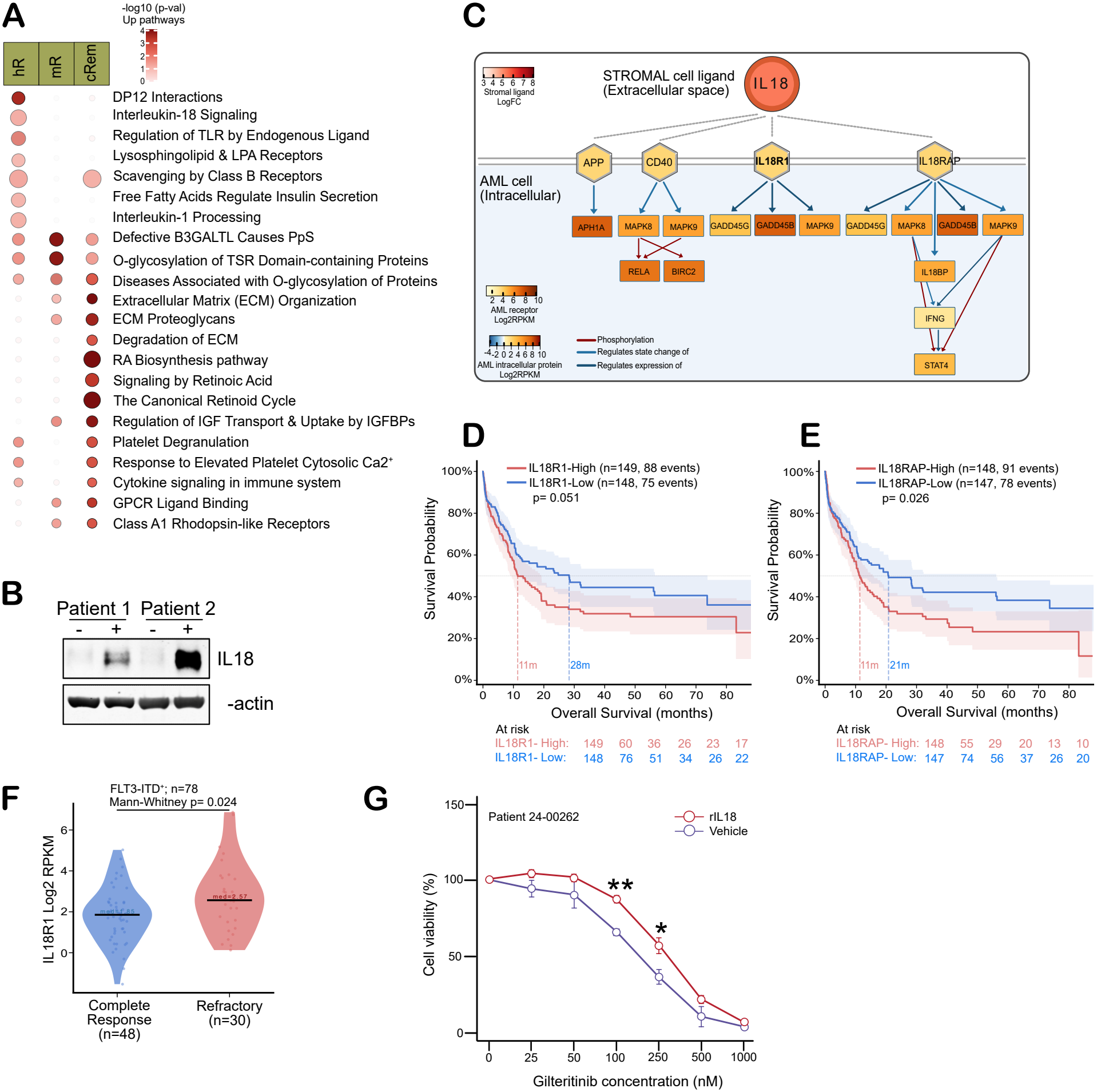
Stromal IL18 drives bone marrow niche inflammation and attenuates gilteritinib sensitivity in FLT3-mutated AML. **A.** Reactome overrepresentation enrichment of the annotated secretome and membrane proteome (post- versus pre-treatment) for hR, mR, and cRem, showing representative upregulated pathways (p<0.05). Dot size denotes gene ratio and color denotes -log₁₀(p-value). **B.** Immunoblot of IL18 in matched bone marrow stromal cells from two hR patients before (−) and after (+) gilteritinib treatment; β-actin was used as a loading control. **C.** Ligand-receptor-intracellular signaling network mapping the stromal ligand IL18 (circle, shaded by stromal log₂ fold-change) to its cognate plasma membrane receptors on FLT3-ITD⁺ AML blasts (hexagons: APP, CD40, IL18R1, IL18RAP; shaded by mean log₂ RPKM in the BeatAML initial-diagnosis cohort, n=110) and downstream intracellular signaling proteins (rounded rectangles, shaded by mean log₂ RPKM), constructed using curated interactome and OmniPath ligand-receptor annotations. Edges denote phosphorylation (red), regulation of protein state change (blue) or regulation of expression (dark blue). **D and E**. Kaplan-Meier overall survival curves stratified by IL18R1 (D) and IL18RAP (E) mRNA expression (log₂ RPKM) in the BeatAML2 initial-diagnosis cohort. Patients were divided into tertiles; high (top tertile) versus low (bottom tertile) expression groups are shown. Groups were compared by two-sided log-rank test (IL18R1: median 11.4 vs 28.3 months, n=149 vs 148, p=0.051; IL18RAP: median 11.4 vs 20.8 months, n=148 vs 147, p=0.026). **F.** IL18R1 expression (log₂ RPKM) in FLT3-ITD⁺ patients (n=78) achieving complete response (n=48) versus refractory disease (n=30) following FLT3-directed therapy; median 1.85 versus 2.57, two-sided Mann-Whitney p=0.024; horizontal bar denotes median. **G.** Viability of *ex vivo* cultured primary FLT3-ITD⁺ AML cells from a patient with FLT3-ITD (allelic ratio 0.3), treated with the indicated concentrations of gilteritinib in the presence of recombinant human IL18 (100 ng/mL) or vehicle; *p<0.05, **p<0.01.

To determine whether FLT3-ITD⁺ blasts are equipped to respond to stromal IL18, we mapped the ligand onto its cognate receptors and downstream signaling network using BeatAML expression data from 110 FLT3-ITD⁺ patients at diagnosis, incorporating robust functional priors drawn from a comprehensive suite of pathway and interaction databases, including OmniPath^15^ ligand-receptor annotations (**Fig. 3C**; Methods). AML blasts expressed IL18R1 and IL18RAP, alongside APP and CD40, with downstream connections to MAPK8/MAPK9, RELA, GADD45B/G, BIRC2 and APH1A, consistent with NF-κB and MAPK-dependent signaling, and convergence on IL18BP and an IFNG-STAT4 node reflecting the canonical Th1-polarizing output of IL18 receptor engagement. DepMap^16^ essentiality data across 28 AML cell lines showed that RELA, BIRC2, and APH1A are core dependencies (most negative median Chronos scores), while IL18RAP, CD40 and GADD45G showed more modest but consistently negative dependency (**Supplementary Fig. 1C**), indicating that AML cells not only express but functionally rely on this receptor-proximal network.

In the BeatAML initial-diagnosis cohort (n=444), high expression of IL18R1 (11.4 versus 28.3 months, p=0.051) and IL18RAP (11.4 versus 20.8 months, p=0.026) was associated with inferior overall survival (**Fig. 3D and 3E**), an association also observed for APP and GADD45G (log-rank p<0.05) and CD40 (log-rank p=0.061) (**Supplementary Fig. 1D-1F**), extending this prognostic significance across the IL18 receptor-proximal signaling module. Additionally, IL18R1 and IL18RAP were strongly co-expressed (ρ=0.672, p<0.001), consistent with their function as a single receptor unit, whereas IL18 was weakly, inversely correlated with IL18R1 (ρ=-0.152, p=0.001) and IL18RAP (ρ=-0.093, p=0.050) and uncorrelated with IL18BP (ρ=0.027, p=0.569), a pattern consistent with stroma-derived ligand acting on a receptor and signaling module intrinsic to, and essential for, the leukemic compartment.

Within the FLT3-ITD⁺ subset, IL18R1 expression was significantly higher in refractory patients than in those achieving complete response (median 2.57 versus 1.85 log₂ RPKM; Mann-Whitney p=0.024; **Fig. 3F**), directly linking receptor expression to clinical resistance. These receptor- and outcome-level associations derive from an independent BeatAML cohort of 444 patients profiled at initial diagnosis, including 110 with FLT3-ITD, providing patient-level corroboration that the stromal ligand nominated here acts on a receptor module that is expressed, functionally required and prognostically adverse within the leukemic compartment. Given these convergent ligand-, receptor- and outcome-level associations, we next asked whether IL18 is functionally sufficient to promote FLT3 inhibitor resistance. Recombinant IL18 significantly increased the viability of primary *ex vivo* cultured FLT3-ITD⁺ AML cells treated with gilteritinib at 100 nM and 250 nM relative to vehicle (**Fig. 3G**), demonstrating that IL18 attenuates FLT3 inhibitor efficacy. Together, these data nominate a stroma-to-blast IL18-IL18R1-IL18RAP axis as a non-cell-autonomous, actionable mechanism of FLT3 inhibitor resistance in AML.

## DISCUSSION

Here we leveraged longitudinal, multi-modal profiling of bone marrow stromal cells from patients with FLT3-mutated AML to identify IL18-centered inflammatory remodeling of the marrow niche as a candidate microenvironmental mechanism of resistance to frontline FLT3-targeted therapy. These findings extend the growing recognition that stromal cells are not passive bystanders but active participants in shaping the response and persistence of AML during targeted therapy^7, 8^.

A key methodological strength of this work is that the S score framework resolved statistically robust, clinically aligned stromal features including IL18, that were undetectable within any single omic layer at conventional significance thresholds (FDR-corrected p<0.05), given the modest cohort size inherent to longitudinal, trial-embedded stromal sampling. This underscores the value of multi-omic integration strategies for extracting reproducible biological signal from small, deeply phenotyped clinical cohorts, where single-platform analysis alone would likely have been insufficient to nominate actionable targets.

Elevated IL18 has previously been reported in the bone marrow mononuclear cell compartment of AML patients, where its expression correlates with FLT3 mutation status, white blood cell count and adverse-risk cytogenetics^17, 18^. Notably, overall IL18 transcript levels in AML patients did not differ significantly from matched healthy controls but did correlate specifically with FLT3 status^18^, consistent with a link between FLT3-mutated disease and IL18 biology. Our findings build on this literature in two respects. First, we localize IL18 induction specifically to the stromal compartment rather than the mixed bone marrow mononuclear cell population profiled previously. Second, to our knowledge, this is the first report that IL18 upregulation is induced by FLT3 inhibitor therapy in the poorest-responding patients, rather than reflecting a static, pre-existing feature of disease biology. This treatment-driven induction, together with the demonstration that AML blasts express and functionally depend on the IL18R1-IL18RAP receptor signaling module, supports a model in which FLT3 inhibition provokes a stromal inflammatory response that feeds back to protect residual leukemic cells. The observation that recombinant IL18 is sufficient to reduce gilteritinib activity in primary blasts further reinforces this circuit as an acquired, non-cell-autonomous mechanism of resistance rather than a fixed disease trait.

The coupling of this inflammatory program to CD36-associated lipid metabolism in the hR niche is consistent with an established role for CD36 as a druggable metabolic vulnerability in AML. CD36 blockade impairs fatty acid uptake and viability of leukemic cells, and CD36-high AML is associated with inferior survival ^19^. CD36 also functions bidirectionally, mediating transfer of lipid cargo between cell populations in the tumor microenvironment^20^. Given that hR stroma upregulates both CD36 and lipid biosynthetic pathways, including metabolic E-series 18(R)-resolvin and aspirin-triggered D-series resolvin biosynthesis, stromal CD36 may facilitate export of bioactive lipid intermediates that are subsequently taken up by CD36-expressing AML blasts, constituting a niche-level metabolic symbiosis. This aligns with our previous work demonstrating increased lipid metabolism in gilteritinib-resistant leukemia cells^4^ and warrants further investigation by direct lipid-tracing experiments.

Conversely, cRem stroma was characterized by enrichment of coagulation and epithelial-mesenchymal transition-associated remodeling programs alongside relative depletion of IL-6/JAK/STAT3 signaling and cholesterol-homeostasis features, a pattern broadly consistent with prior work linking these pathways to AML persistence and therapy resistance^21, 22, 23^. cRem stroma also showed significant enrichment of retinoic acid biosynthesis and signaling pathways (adjusted p<0.05), driven by CYP26B1, DHRS9 and RDH5, raising the possibility that clinical remission is also accompanied by restoration of stromal retinoid metabolism, previously implicated in maintaining a quiescence-supportive bone marrow microenvironment^24^. The attenuation of these programs specifically in patients achieving clinical remission strengthens the biological plausibility that resolution of stromal inflammatory and metabolic support, rather than depletion of leukemic blasts alone, may contribute to durable response.

Several aspects of this work point toward clear next steps. The five-patient discovery cohort, profiled longitudinally across four omic layers, warrants extension to larger, multi-institutional cohorts to establish the prevalence of the IL18-high resistance phenotype and its relationship to allelic burden and co-mutation status. Single-cell or spatial profiling of paired marrow aspirates would directly localize IL18R1-IL18RAP expression to the leukemic compartment *in situ*, complementing the bulk BeatAML associations reported here. Building on the *ex vivo* viability data, *in vivo* modeling, such as patient-derived xenografts with IL18 pathway blockade combined with FLT3 inhibition, would test whether disrupting this axis restores drug sensitivity in a physiologic niche context. Finally, defining the upstream link between CD36-dependent lipid metabolism and IL18 induction in resistant stroma, potentially through eicosanoid or inflammasome-activating intermediates, offers a mechanistic axis worth pursuing.

Nonetheless, the convergence of ligand-level induction, receptor-level dependency, prognostic significance, and functional sufficiency positions the stromal IL18-IL18R1-IL18RAP axis as a rational, biologically grounded candidate for therapeutic intervention, whether through IL18 neutralization, IL18R1 blockade or combination with FLT3-targeted agents, to overcome microenvironment-driven resistance in FLT3-mutated AML.

## ACKNOWLEDGEMENT

RNA sequencing was performed by the OHSU Massively Parallel Sequencing Shared Resource. The metabolomics datasets in this study were generated at the National Institutes of Health P30CA06934-funded Mass Spectrometry Metabolomics Shared Resource Facility (RRID SCR_021988) at the University of Colorado.

## AUTHOR CONTRIBUTIONS

Conceptualization: E.T., S.K.J., R.K.G. and A.E.. Investigation: R.K.G., A.E., E.T., S.K.J., P.D.P., S.J.G., S.A., I.P., G.P., S.P., J.A.R. and A.D.. Visualization: R.K.G., S.A. and G.P.. Formal Analysis: R.K.G., S.A., I.P., G.P., D.B., S.K.M., P.D.P., S.J.G., C.H., K.K.W., R.K.C., M.A.G. and H.M.. Curation: C.W., S.P., S.A. and R.K.G.. Writing- Original Draft: R.K.G.; Writing- Review and Editing: E.T., A.E., S.K.J., C.E.T. and R.K.G. Funding Acquisition: E.T. and A.E.

## ETHICS APPROVAL STATEMENT

This study was approved by the Oregon Health & Science (OHSU) Institutional Review Board (IRB) under protocol IRB0004422. All studies involving human samples were conducted in accordance with the ethical standards of the institutional research committee and the principles outlined in the Declaration of Helsinki.

## PATIENT CONSENT STATEMENT

Informed consent was obtained from all patients prior to the collection of bone marrow aspirates for research use under the OHSU IRB-approved protocol (IRB00004422).

## METHODS

### Primary patient cells and immunoblotting

Bone marrow aspirates were obtained from AML patients after informed consent under an OHSU Institutional Review Board-approved protocol (IRB00004422) and processed as described before^25^. Mononuclear cells were isolated by Ficoll gradient centrifugation, and red blood cells were lysed with ACK lysis buffer for 30 min on ice. Cells were plated on 15 cm dishes in MEM-α supplemented with 20% fetal bovine serum, 100 U/mL penicillin/100 μg/mL streptomycin, 2 mM L-glutamine, and 0.25 μg/mL fungizone, and cultured at 37°C in 5% CO₂. Non-adherent cells were removed and fresh media added successively over 48 hr and 72 hr post-plating. Adherent stromal cells were expanded over a maximum of three passages before use in experiments. Immunoblotting was performed using primary antibodies against IL18 (Cat. # 10663-1-AP, Proteintech), CD36 (Cat. # A700-238, Fortis Life Sciences), and β-actin (Cat. # A2228, Sigma-Aldrich). Primary antibodies were detected using IRDye 800CW goat anti-rabbit IgG (Cat. # 926-32211, LI-COR) or IRDye 680RD goat anti-mouse IgG (Cat. # 926-68070, LI-COR) secondary antibodies, and images were acquired on a LI-COR Odyssey imaging system.

### Cell viability assays

Cell viability was assessed using the CellTiter 96 Aqueous One Solution Cell Proliferation Assay (Promega, Cat. # G3580) according to the manufacturer’s instructions. Primary AML patient cells were seeded at 10,000 cells per well in 384-well plates (50 μL per well, triplicate). Cells were treated for one week with the indicated concentrations of gilteritinib (Selleck Chemicals, Cat. # S7754) dissolved in DMSO, dispensed using an HP D300e Digital Dispenser (Tecan), in the presence or absence of recombinant human IL-18 (100 ng/mL; R&D Systems, Cat. # 9124-IL) dissolved in PBS. Vehicle-treated cells served as controls. At assay endpoint, MTS reagent (20 μL) was added to each well and absorbance at 490 nm was measured 4 hours later using a Synergy 2 plate reader (BioTek, Agilent Technologies). Absorbance values were normalized to vehicle-treated controls. Data are presented as mean ± standard deviation (SD) across replicates. Group differences in cell viability were assessed using a two-tailed Welch’s unpaired t-test with Holm-Šídák correction for multiple comparisons. Statistical analyses were performed using GraphPad Prism (v8.0).

### Multiplexed (Phospho)Proteomics by mass spectrometry

#### Sample Processing

Bone marrow stromal cells were lysed in fresh lysis buffer comprising 8 M urea (Cat. #U1250, Sigma-Aldrich), 50 mM Tris, pH 8.0, 75 mM sodium chloride, 1 mM ethylenediaminetetraacetic acid (EDTA), 2 µg/mL aprotinin (Cat. #A1153, Sigma-Aldrich), 10 µg/mL leupeptin (Cat. #11017101001, Roche), 1 mM PMSF in ethanol, 10 mM sodium fluoride, 1% phosphatase inhibitor cocktails 2 and 3 (Cat. #P5726 and #P0044, Sigma-Aldrich), 20 µM PUGNAc, and 0.01 U/µL benzonase. Lysates were centrifuged at 18,000 × g for 10 min to remove cellular debris, and the protein-containing supernatant was transferred to a fresh tube for digestion. Protein concentrations were normalized across all samples following quantification by BCA assay (Cat. #23250, Thermo Fisher Scientific). Samples were reduced with 5 mM dithiothreitol (DTT; Cat. #D0632, Sigma-Aldrich) for 1 h at 37°C with shaking at 800 rpm, then alkylated with 10 mM iodoacetamide (IAA; Cat. #I1149, Sigma-Aldrich) for 45 min at 25°C and 800 rpm in the dark. Samples were diluted 4-fold with 50 mM Tris-HCl, pH 8.0, and digested with Lys-C (1:20 enzyme:substrate ratio; Cat. #125-05061, Wako) for 2 h at 25°C with shaking at 800 rpm. Trypsin (1:20 enzyme:substrate ratio; Cat. #V5280, Promega) was then added and samples were incubated for 14 h at 25°C with shaking at 800 rpm. Digestion was quenched with formic acid (1% v/v final), and samples were centrifuged at 1,500 × g for 15 min to remove remaining debris. Resulting peptides were desalted using C18 solid-phase extraction (SPE) cartridges (Sep-Pak, Waters).

#### TMT Labeling

Desalted peptides were divided into four TMT 11-plex sets, each containing approximately 3 mg of total peptide. Each sample was reconstituted in 50 mM HEPES, pH 8.5, to a concentration of 5 µg/µL. Each isobaric tag aliquot was dissolved in 250 µL anhydrous acetonitrile to a final concentration of 20 µg/µL and added to the corresponding sample at a 1:1 peptide:label ratio. Samples were incubated for 1 h at 25°C and 400 rpm, then diluted to 2.5 mg/mL with 50 mM HEPES, pH 8.5, 20% acetonitrile (ACN). Labeling reactions were quenched with 5% hydroxylamine and incubated for 15 min at 25°C and 400 rpm. Samples were then combined by plex set, concentrated by vacuum centrifugation, and subjected to a final C18 SPE cleanup. Each TMT 11-plex experiment was fractionated into 96 fractions by high-pH reversed-phase chromatography and concatenated into 12 global fractions for MS analysis.

#### Phosphopeptide Enrichment by IMAC

For each plex, six samples were generated by concatenating the 12 global TMT fractions prior to analysis. Fe³⁺-NTA agarose beads were freshly prepared from Ni-NTA agarose beads (Cat. # 30210, Qiagen) for phosphopeptide enrichment. Peptides were reconstituted to 0.5 µg/µL in 80% ACN, 0.1% TFA and incubated with 40 µL of bead suspension for 30 min at room temperature (RT) in a thermomixer set at 800 rpm. Beads were washed with 100 µL of 80% ACN, 0.1% TFA, followed by 50 µL of 1% FA, to reduce nonspecific binding. Phosphopeptides were eluted with 210 µL of 500 mM K₂HPO₄, pH 7.0, directly onto C18 StageTips and subsequently eluted from the C18 material with 60 µL of 50% ACN, 0.1% FA. Samples were dried by vacuum centrifugation and reconstituted in 12 µL of 3% ACN, 0.1% FA.

#### LC-MS/MS Analysis

Peptide fractions were separated using a nanoAcquity UPLC system (Waters) equipped with an in-house-packed 75 µm i.d. × 25 cm C18 column (1.9 µm ReproSil-Pur 120 C18-AQ; Cat. #r119.aq, Dr. Maisch GmbH). A 100-min gradient from 95% mobile phase A (0.1% [v/v] formic acid in water) to 19% mobile phase B (0.1% [v/v] FA in acetonitrile) was applied to each fraction. The LC system was coupled to an Orbitrap Fusion Lumos mass spectrometer (Thermo Fisher Scientific) for MS/MS analysis. MS1 spectra were acquired from 350-1800 *m/z* at a resolution of 60,000. MS2 spectra were collected using a top-speed method at a resolution of 50,000, with an isolation window of 0.7 *m/z* for higher-energy collisional dissociation (HCD) fragmentation. Singly charged species were excluded, and the dynamic exclusion window was set to 45 s.

#### Raw Data Processing

Raw MS data were processed in MaxQuant (v1.6.7.0), with database searching and downstream statistical analysis carried out as described before^26, 27^. Spectra were matched against a *Homo sapiens* (taxonomy ID 9606) reference proteome from UniProt. Search parameters specified trypsin digestion with up to two missed cleavages, fixed cysteine carbamidomethylation and variable methionine oxidation plus N-terminal acetylation. Phosphoproteomic searches additionally allowed variable phosphorylation on serine, threonine and tyrosine residues. Peptide and protein identifications were filtered to a 1% false discovery rate.

Quantified proteins were required to have at least two total peptides, at least one unique peptide, and valid values in ≥70% of samples. Phosphosites were retained only if their localization probability was ≥0.7. Reverse database hits and known contaminants were removed from the MaxQuant output (proteinGroups.txt and Phospho (STY)Sites.txt). TMT reporter ion intensities were log2-transformed, normalized by Quantile regression, and corrected for batch effects across the three TMT plexes using ComBat^28^. Differential abundance was assessed with the LIMMA package^29^, fitting linear models and applying moderated t-tests with Benjamini-Hochberg FDR correction.

### Metabolomics

Metabolomics Sample Preparation: Metabolites were extracted from AML stromal cells at an estimated density of 5 × 10⁶ cells/mL in cold methanol. Samples were vortexed vigorously for 30 min at 4°C. For metabolomics analysis, 150 µL of the resulting suspension was transferred to a new tube, and 90 µL of cold acetonitrile and 60 µL of cold water were added. Metabolomics extraction samples were vortexed for an additional 30 min at 4°C, and both extraction sets (lipidomics and metabolomics) were then centrifuged for 10 min at 18,213 × g. Supernatants were analyzed by ultra-high-pressure liquid chromatography-mass spectrometry (UHPLC-MS) using a 10 µL injection volume on a Vanquish UHPLC system coupled to a Q Exactive mass spectrometer (Thermo Fisher Scientific). Lipids (methanol extracts) were resolved on an ACQUITY HSS T3 column (1.8 µm, 2.1 × 150 mm; Cat. # 176001133, Waters) using 15-min and 17-min gradient methods for positive and negative ion modes, respectively, as previously described^4^. Polar metabolites were resolved on a Kinetex C18 column (1.7 µm, 2.1 × 150 mm; Cat. # Kinetex C18 column (1.7 µm, 2.1 × 150 mm; Cat. # 00F-4475-AN, Phenomenex) using a 5-min gradient in both positive and negative ion modes, as previously described^30^.

#### Data Processing

Following data acquisition, raw files were converted to .mzXML format using the RawConverter application. Metabolites were identified and integrated using Maven (Princeton University) in conjunction with the KEGG database and an in-house standard library. Lipids were annotated and integrated using LipidSearch software (Thermo Fisher Scientific). Technical pooled samples were prepared from all samples and used for quality control assessment as previously described^31^. Data were normalized to total protein concentration as reported before^32^. Statistical analyses were performed as described for proteomics data.

### Transcriptomics

#### Sample Processing

Total RNA was profiled for integrity on a 2100 Bioanalyzer (Agilent). RNA-seq libraries were prepared from the RNA using the TruSeq Stranded mRNA Library Prep kit (Illumina). Briefly, poly(A)+ RNA was selected using oligo-dT-coated magnetic beads. The poly(A)+ RNA was then fragmented using heat and divalent cations. The fragmented RNA was converted to double stranded cDNA using random hexamers. The stranded orientation of the library was fixed by using dUTP in the second strand synthesis. The double stranded DNA was then adenylated and ligated to standard Illumina dual-indexed adapters to create the libraries. Libraries were amplified by limited rounds of polymerase chain reaction, profiled on a 4200 Tapestation (Agilent) and quantified using real time polymerase chain reaction with the NGS Library Quantification Kit (Roche/Kapa Biosystems) on a StepOnePlus Real Time PCR Workstation (Thermo/ABI). Libraries were mixed and sequenced on a NovaSeq 6000 (Illumina). Base call files were converted to fastq files using bcl2fastq software (Illumina).

#### Data Processing

RNA-seq data processing. Paired-end RNA-sequencing FASTQ files from the stromal samples included in the study were quantified using Salmon version 1.10.0 against a transcriptome index generated from human GENCODE release 44. Salmon was run with automatic library-type detection (-l A) and mapping validation enabled (--validateMappings). Transcript-level abundance estimates generated by Salmon were imported into R using the tximport package and summarized to the gene level using transcript-to-gene mappings from the corresponding annotation. Gene-level estimated counts and transcripts per million (TPM) values were extracted from the resulting tximport object for downstream analyses. For differential expression analysis, gene-level counts were converted to log2 counts per million (logCPM) and subjected to quantile normalization within the voom pipeline of the limma package to account for the count-based nature and mean-variance relationship of the data. Differential abundance was then assessed by fitting linear models to the normalized data and applying moderated t-tests with Benjamini-Hochberg false discovery rate (FDR) correction.

### Multi-Omics Integration and S Score Derivation

To prioritize gene-level alterations consistently supported across multiple molecular layers, we implemented our integrative framework, enabling systematic integration of transcriptomic, proteomic, phosphoproteomic and metabolomic datasets into a single composite metric, which we refer to as the S score.

For each dataset, log2 fold-change values were converted to z-scores by subtracting the dataset mean and dividing by its standard deviation, allowing features from datasets with different dynamic ranges and distributions to be placed on a common scale:

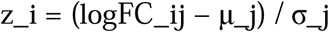

where μ_j and σ_j denote the mean and standard deviation of logFC values within dataset *j*.

Each z-score was then scaled by a dataset-specific weight (w_j) that combined two factors: a fixed biological coefficient reflecting the relative emphasis placed on each omics layer, and the inverse square root of the number of quantified features in that dataset (N_j), which corrects for differences in dataset size:

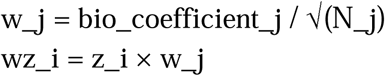

Biological coefficients were set to 0.5 for the proteome, phosphoproteome and metabolome datasets, and 0.3 for the transcriptome (RNA) dataset, enabling proportional weighting of z-scores (wz_i) based on matrix size and biological informativeness when integrating signals across data types.

Features were then matched across datasets by gene identifier, and for each gene, weighted z-scores were summed across all omics layers in which that gene was quantified, yielding a combined weighted z-score:

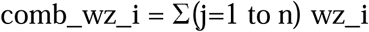

A composite weight was calculated as the square root of the sum of squared individual dataset weights contributing to that gene:

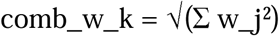

The final S score was obtained by dividing the combined weighted z-score by this composite weight:

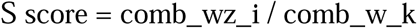

This normalization ensures that S scores remain comparable across genes regardless of how many omics layers contributed data for a given gene. P-values were derived under a standard normal distribution assumption and corrected for multiple hypothesis testing using the Benjamini-Hochberg procedure, yielding an S score-associated adjusted p-value for each gene.

### BeatAML2 cohort gene expression and survival analyses

RNA sequencing gene expression data (log₂ RPKM) and clinical annotations were obtained from the full Beat AML cohort study^33^ (cBioPortal study ID: aml_ohsu_2022), accessed through cBioPortal^34^ (cbioportal.org). Expression data for IL18, IL18R1, IL18RAP, IL18BP, and other IL18 signaling network genes (CCR5, CD40, APP, GADD45B, GADD45G, MAPK8, MAPK9, IFNG, STAT4, RELA, BIRC2 and APH1A) were retrieved from the RNA-seq molecular profile aml_ohsu_2022_rna_seq_v2_mrna. Analyses were restricted to samples collected at initial diagnosis (450 samples); where a patient contributed more than one initial-diagnosis sample (n=2), the sample with the higher IL18 expression value was retained, yielding 448 patients. Four patients with missing or zero survival time were excluded from survival analyses, giving a final overall survival cohort of n=444 (245 deaths). FLT3-ITD status was determined by the union of the clinical FLT3_ITD annotation and somatic in-frame insertion detection in the FLT3 mutation profile, yielding n=110 FLT3-ITD positive patients. For treatment response analyses, only patients with a documented Complete Response (CR) or Refractory outcome were retained (n=78; CR=48, Refractory=30), excluding patients with CRi (n=3), Unknown (n=14) or missing response annotation (n=15). Treatment regimens were heterogeneous, reflecting standard-of-care practice at enrolling institutions, and included conventional chemotherapy (e.g. 7+3, HiDAC, FLAG-IDA), FLT3 inhibitor monotherapy (sorafenib, midostaurin, gilteritinib, quizartinib, crenolanib), combinations of chemotherapy or hypomethylating agents with a FLT3 inhibitor (e.g. decitabine plus midostaurin, azacitidine plus sorafenib), and transplant conditioning regimens. Of the 78 response-evaluable patients, 18 (23.1%) received a regimen containing at least one FLT3 inhibitor. For survival analyses, patients were independently assigned to tertile groups based on the expression distribution across all 448 initial-diagnosis patients. Overall survival was compared between the highest and lowest expression tertiles using Kaplan-Meier estimation and the two-sided log-rank test, with 95% confidence intervals derived from Greenwood’s formula (Mid tertile excluded). IL18R1 expression was compared between CR and Refractory FLT3-ITD patients using the two-sided Mann-Whitney U test. Spearman rank correlation was used to assess co-expression relationships between IL18 signaling axis genes. All statistical tests were two-sided with a significance threshold of p<0.05, applied to the mechanistic IL18 network gene set derived from the pan-omic stromal discovery cohort.

---

**Supplementary Figure 1.**
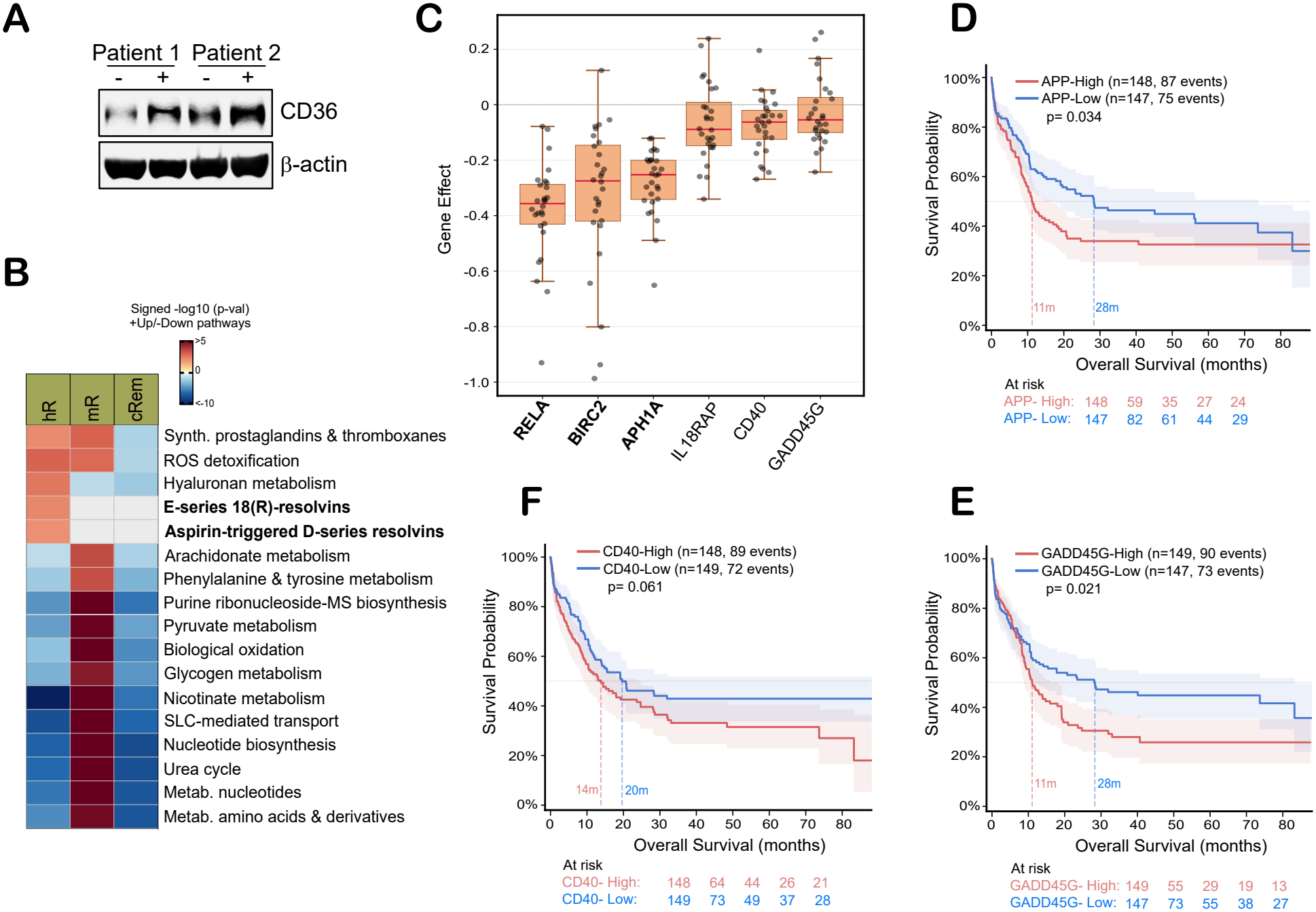
High-resistance-specific enrichment of lipid biosynthesis pathways and clinical significance of IL-18 signalling network genes in AML. **A.** Immunoblot of CD36 in matched bone marrow stromal cells from two hR patients before (−) and after (+) gilteritinib treatment; β-actin was used as a loading control. **B.** Reactome ORA of HMDB-annotated bone marrow stromal cell metabolites across hR, mR, and cRem states. Signed -log₁₀(p-value) reflects enrichment among upregulated (red) or downregulated (blue) metabolites. **C.** CRISPR-Cas9 gene effect scores (CERES) from DepMap (24Q2) across 28 AML cell lines for IL-18 signalling network genes. Negative scores indicate essentiality. Red line, median; each dot represents an AML cell line. **D.-F.** Kaplan–Meier overall survival curves stratified by CD40, APP, and GADD45G mRNA expression (log₂ RPKM) in the BeatAML2 initial-diagnosis cohort. Patients were divided into tertiles; high (top tertile) versus low (bottom tertile) expression groups compared by two-sided log-rank test (CD40: median 14 vs 20 months, n=148 vs 149, p=0.061; APP: median 11 vs 28 months, n=148 vs 147, p=0.034; GADD45G: median 11 vs 28 months, n=149 vs 147, p=0.021).

